# Benchmarking Deuterated TMTpro Proteomics on the Orbitrap Tribrid Apex MultiOmics Mass Spectrometer Reveals Complementary Strategies for Quantifying Motor Neuron Differentiation

**DOI:** 10.64898/2026.12.21.775874

**Authors:** Katelyn M. Caric, Emily M. Arnold, Jolene M. Duda, Whitney R. Smith-Kinnaman, Emma H. Doud, Derrick J. Morton, Amber L. Mosley

**Author notes:** These authors contributed equally to this work (Katelyn M. Caric, Emily M. Arnold).

## Abstract

Neuronal differentiation involves coordinated increases in neuronal proteins and decreases in cell proliferation and pluripotency proteins. To assess quantitative performance, we benchmarked three proteomics acquisition methods using the same 31-plex TMTproDeuterated (TMTproDeu) experiments on human induced pluripotent stem cell-derived motor neuron samples: data-dependent MS2 (DD-MS2) on an Orbitrap Tribrid Eclipse mass spectrometer, and DD-MS2 and real time search synchronous precursor selection MS3 (RTS-SPS-MS3) using IRMPD both on an Orbitrap Tribrid Apex MultiOmics mass spectrometer. Overall, protein-level abundance and differentiation-associated fold-change patterns were highly correlated across workflows. Apex DD-MS2 retained more identified peptides for quantitation for proteins with at least three unique peptides detected, outperforming the other methods. For neuronal differentiation markers of interest, Apex DD-MS2 yielded much lower coefficients of variation than Eclipse DD-MS2. Apex RTS-SPS-MS3 produced a broader fold-change distribution than either DD-MS2 workflow, consistent with reduced ratio compression, while still quantifying more proteins than the Eclipse DD-MS2 experiments. These findings show complementary trade-offs using the Orbitrap Tribrid Apex MultiOmics mass spectrometer for assessment of neuronal differentiation from hiPSC models. Apex DD-MS2 improved quantitative retention, precision, and depth of coverage whereas Apex RTS-SPS-MS3 captured a broader dynamic range of abundance changes during motor neuron differentiation.

**GRAPHICAL ABSTRACT:** 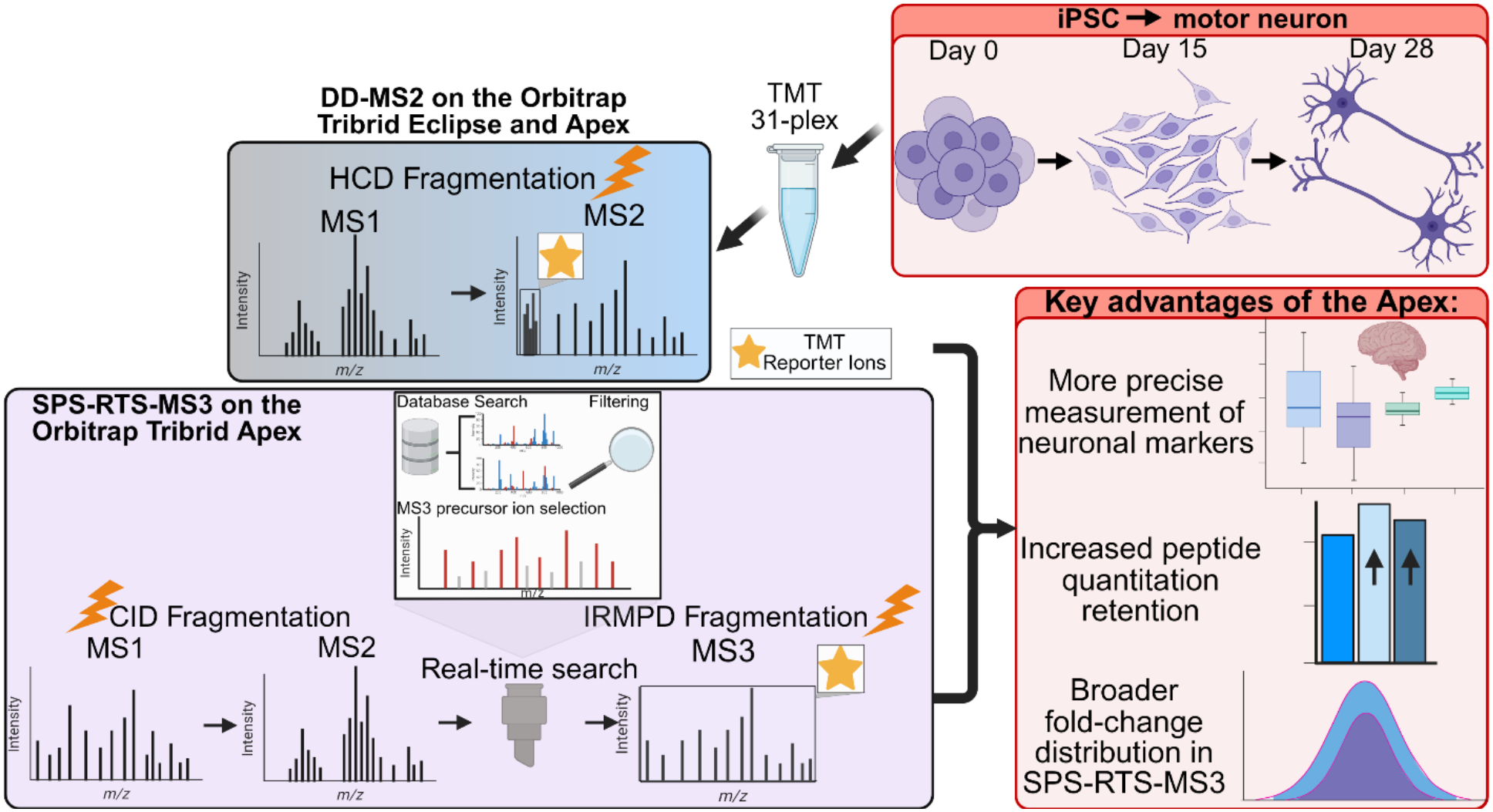

## INTRODUCTION

Mass spectrometry (MS)-based bottom-up proteomics is a leading approach for measuring protein abundance, post-translational modifications, and protein interactions at the proteome scale^1–3^. Isobaric labeling with tandem mass tags (TMT), in which peptides from different samples are conjugated to isobaric tags that release unique reporter ions upon fragmentation, allows for a reduction of missing quantitative values reducing the need for imputation within a single multiplex ^4–8^,. Multiplexing capacity has grown from the original 6-plex tags to 35 samples, allowing multiple conditions, time points, and biological replicates to be quantified in one experiment^5, 9–11^. Despite these advances, TMT-based quantitation still has several limitations, including ratio compression. Ratio compression occurs when multiple precursor m/z species are co-isolated and simultaneously fragmented and quantified during MS2-based acquisition. This leads to the measured reporter ions being a mixed population thereby reducing the measured fold change magnitude for significantly changing proteins thereby under-representing biological differences^12, 13^. Strategies such as Field Asymmetric Ion Mobility Spectrometry (FAIMS) or other gas phase ion separation can reduce this precursor co-isolation, though this can add optimization steps during method development^14^. Stringent data filtering during analysis such as not including quantification of precursors with known high co-isolation in the MS2 can also help reduce the downstream impact of co-isolation ratio compression. To reduce ratio compression while optimizing duty cycle efficiency, several additional strategies have been developed including reduction of the precursor ion isolation width for MS2 acquisition, and synchronous precursor selection MS3 (SPS-MS3) with or without real-time search (RTS)^15–19^. SPS-MS3 removes much of the background signal by adding a round of specific fragment ion isolation prior to HCD release of the isobaric reporter, but the extra scan step can lower overall sensitivity and duty cycle length^15, 16, 20^. RTS builds on SPS-MS3 improvements by triggering MS3 scans only on fragment ions from confidently identified peptides following a short “on-the-fly” protein database search following MS2 fragmentation, but this also contributes to overall duty cycle lengthening which can reduce the number of quantified targets^17, 18^.

TMTproDeu-multiplexing increases analytical challenges because the reporter ions of the 35-plex differ only by a few milliDaltons, requiring high resolution Orbitrap detection for either MS2- or MS3-based strategies, leading to slower relative acquisition^10^. In addition, the deuterated forms of the TMTpro labels have slightly shifted retention time, meaning that not all species in the multiplex have the same apex peak retention time^10^. Additional hardware and software solutions to address duty-cycle length and TMT-related ratio compression are greatly needed. The Orbitrap Tribrid Apex MultiOmics mass spectrometer (Thermo Fisher, hence Apex MS) was designed to address several of these limitations through faster acquisition speeds, additional options for parallelized ion processing, and new fragmentation approaches to improve signal-to-noise for isobaric reporter ion quantitation compared to previous generations of Orbitrap Tribrid instruments, including the Orbitrap Tribrid Eclipse mass spectrometer (hence Eclipse MS)^21–25^. The Apex builds on previous Tribrid designs, which integrate a quadrupole mass filter, an Orbitrap mass analyzer, and a linear ion trap in a single instrument^21, 26^. Notably, the commercial Apex instrument can be configured with an infrared multiphoton dissociation (IRMPD) laser as an additional fragmentation option, which in this work is used in place of HCD to generate TMT reporter ions during SPS-MS3 acquisition, while HCD is retained for MS2-based acquisition^22–24^. IRMPD activates ions with photons rather than gas phase collisions providing a distinct route to reporter ion generation in SPS-MS3 workflows, and its performance for multiplexed, isobaric-labeled quantitation has not been established within the Apex Tribrid system to date. For TMT workflows, greater sensitivity should improve the detection of lower abundant peptide ions, while faster acquisition speeds should make it more practical to collect the high-resolution reporter ion scans required for the TMTproDeu 35-plex RTS-SPS-MS3 acquisition while reducing the MS3 duty cycle relative to prior Orbitrap Tribrid instruments^10, 15–17^.

Human induced pluripotent stem cell (hiPSC) differentiation into neurons is a demanding test case for quantitative proteomics because the proteome is extensively remodeled across the time course. Pluripotency-associated proteins such as OCT4 and cell-cycle proteins decline as cells exit proliferation, and cytoskeletal, synaptic, and other neuronal proteins rise from low levels to high abundance as progenitors mature into motor neurons^27–31^. A single experiment must therefore quantify proteins that change in opposite directions and by different magnitudes, across a wide range of baseline protein abundances. Capturing this dynamic range is difficult in isobaric-labeled proteomics for several reasons. Proteins that are scarce in one differentiation state generate reporter ion signals near the noise floor, which limits quantitative accuracy at the extremes of the distribution. In addition, co-isolated interfering peptides can add background to the reporter ions, compressing large fold changes toward one and understating true biological differences^12, 13^. This distortion is greatest for lower-abundance proteins, whose reporter signals are most easily overwhelmed by background. Methods that reduce interference can recover more of this range, but as described above they often reduce sensitivity and lengthen the duty cycle, creating a trade-off between measured dynamic range and proteome coverage. This study benchmarks the analytical performance of two acquisition methods on the Orbitrap Tribrid Apex relative to the Orbitrap Tribrid Eclipse using isogenic hiPSC-derived spinal motor neurons carrying wild-type or neurodevelopmental disease-relevant variants over a 28-day spinal motor neuron differentiation protocol ^32, 33^. This differentiation system provides a biologically complex test case since it spans pluripotent (day 0), motor neuron progenitor (day 15), and differentiated motor neuron states (day 28) with coordinated changes in marker proteins for each cellular state.

## EXPERIMENTAL METHODS

### Cell Culture

PGP-1 EXOSC3 variant 1 and EXOSC3 variant 2 homozygous knock-in hiPSC lines, along with an isogenic EXOSC3-WT control, were generated using CRISPR/Cas9 by Synthego. Two clonal populations were independently expanded and used for all experiments. Genotypes were confirmed by Sanger sequencing, both by the vendor and in house, and all cell lines were regularly tested for mycoplasma. hiPSCs were cultured in eTeSR™ (STEMCELL Technologies) supplemented with 100 U/mL penicillin and 100 µg/mL streptomycin (Cytiva), at 37 °C with 5% CO2. Cells were dissociated every 3–4 days using Accutase (Innovative Cell Technologies) and replated in eTeSR™ with 0.25 µg/cm2 iMatrix-511 (ReproCELL) and 10 µM Y-27632 (STEMCELL Technologies). Y-27632 was washed out 24 hours after passaging, and cells were fed daily.

PGP-1 cell lines were differentiated in parallel using a published motor neuron differentiation protocol^32, 33^ in N2B27 medium supplemented with CHIR99021, SB431542 and dorsomorphin, followed by retinoic acid and SAG, then DAPT, with BDNF, GDNF and CNTF from the motor neuron progenitor stage onward. Cells were collected for proteomics experiments at day 0, prior to the addition of differentiation media (hiPSCs), at day 15 (motor neuron progenitors), and at day 28 (motor neurons), from 3 independent differentiations per genotype. Cells were dissociated with Accutase on day 0 or Accumax (Innovative Cell Technologies) on days 15 and 28, washed with 1× PBS, flash frozen in liquid nitrogen, and stored at −80 °C prior to protein extraction.

### Immunofluorescent Imaging

Cells were seeded at a density of 100,000-150,000 cells per well on Ibidi treat 8-well slides (Ibidi) coated with iMatrix-511 (Reprocell) on days 0-15, or PDL (Sigma) and Laminin (Sigma) on days 16-28, for two to three days prior to fixation. Cells were washed with 1x PBS (Corning) and were fixed using fresh 3% PFA (Thermo Scientific) for 10 minutes at room temperature, permeabilized in 0.5x Triton (Sigma) for 5 minutes at room temperature and blocked using 1% BSA (Sigma-Aldrich) for 30 minutes. Cells were stained overnight at 4°C in primary antibodies diluted in 1% BSA: rabbit anti-OCT4 (1:1000, Thermo Scientific), goat anti-SOX2 (1:200, R&D), rabbit anti-OLIG2 (1:1000, Proteintech), chicken anti-MAP2 (1:5000, Abcam), and mouse anti-ISL1/2 (1:500, DSHB). Cells were washed 5x for 5 minutes in 1x PBS prior to staining for 1 hour in the dark at room temperature in Alexa Fluor secondary antibodies diluted in 1% BSA. Secondary antibodies were used at 1:1000 (goat anti-rabbit Plus 647, Invitrogen; goat anti-rabbit Plus 488, Invitrogen; goat anti-mouse 647, Invitrogen; chicken anti-rabbit 647, Invitrogen), 1:500 (goat anti-chicken Plus 488, Invitrogen), or 1:200 (chicken anti-goat 488, Invitrogen). Cells were washed 3x for 5 minutes in 1x PBS, and nuclei were stained using Hoechst 33342 (Thermo Fisher Scientific) at a 1:1000 dilution in 1x PBS for 30 minutes. Slides were stored in 1x PBS, wrapped in parafilm in the dark until imaging. Confocal images were taken using the Leica MICA and Leica Stellaris microscopes.

### Proteomics Sample Preparation

Sample preparation, mass spectrometry analysis, bioinformatics, and data evaluation for quantitative proteomics experiments were performed in collaboration with the Indiana University Proteomics Center for Proteome Analysis at the Indiana University School of Medicine similarly to previously published protocols^34, 35^. Cell pellets (27, n = 3 per condition) were resuspended in 300 µL extraction buffer, (40 mM Hepes, pH 7.5, 200 mM NaCl, 5 mM beta glycerophosphate, 0.1 mM sodium orthovanadate, 1X Roche EDTA free mini complete, 2 mM TCEP, 0.4% NP-40) and transferred to Bioruptor tubes. Cells were lysed via Bioruptor (Diagenode), 30s on/30s off, for 30 cycles. Samples were then clarified and a detergent compatible protein assay was used to determine protein concentration. 50µg of each sample was precipitated in 20% trichloroacetic acid (TCA) overnight and washed with acetone. Precipitated proteins were resuspended in 8M Urea in 100 mM Tris-HCl (pH 8.0).

Proteins were reduced with 5 mM tris(2-carboxyethyl)phosphine (TCEP) for 30 min at room temp and alkylated with 10 mM chloroacetamide (CAM) for 30 min at RT in the dark. Samples incubated with trypsin/Lys-C mix (1:25 protease:substrate ratio) for 4 hours, then were diluted with 100 mM Tris-HCl to reduce urea concentration to less than 1M and digested overnight at 35 C then quenched with 0.4% trifluoroacetic acid (TFA). Peptides were desalted on a 50 mg Sep-Pak C18 Vac (Waters Corporation) using a vacuum manifold. Peptides were eluted with 70% acetonitrile (ACN) and 0.1% formic acid (FA), dried by speed vacuum, and resuspended in 50 mM triethylammonium bicarbonate (TEAB, pH 8.5).

TMTpro 18plex and TMT deuterated 16plex were resuspended in acetonitrile and used for labeling equal volumes of each sample for 2 hours at room temperature. Bridge channels were generated as described previously^10^. Labeling reactions were quenched with 5% hydroxylamine, and labeled peptides were checked for labeling efficiency (>98%) prior to being mixed to create the multiplexes. TMT lot numbers can be provided upon request. Peptide mixtures were desalted and fractionated using 50 mg Sep-Pak C18 Vac columns (Waters Corporation). Peptides were eluted in 12.5%, 15%, 17.5%, 20%, 22.5%, 25%, 30%, and 70% acetonitrile in 0.1% triethylamine. Fractions were dried in speed vacuum and resuspended in 0.1% formic acid.

### Liquid-Chromatography (LC) MS2 Data Dependent Acquisition on the Eclipse MS

LC-MS/MS on an Orbitrap Tribrid Eclipse mass spectrometer (Thermo Fisher) was performed at the Center for Proteome Analysis at Indiana University School of Medicine. Digested peptides were separated using an EASY-nLC 1200 (Thermo Fisher) over a 180-minute gradient with an IonOpticks Aurora C18 column (25 cm × 75 µm) at 300 nL/min and analyzed using a data-dependent acquisition method on the Orbitrap Tribrid Eclipse (Thermo Fisher). MS1 scans were acquired using FAIMS compensation voltage (CV) settings of -30V, -40V, and -50V, a 1.3 s cycle time and an Orbitrap resolution of 60,000 over 400–1600 m/z. Precursors were selected using the MIPS (monoisotopic precursor selection), charge state (z=2-6), dynamic exclusion (60 seconds), and intensity filters (2.5e4). MIPS isolation window center was set to most abundant peak. Dynamic exclusion was set to exclude after n=1 times with ±5 ppm mass tolerance. The dynamic exclusion settings were shared across FAIMS CVs, and a dependent scan was performed on all precursor charge states. Selected precursors were isolated in the quadrupole with a 0.7 m/z isolation window and fragmented by higher-energy collisional dissociation (HCD) with a normalized collision energy of 37%. MS2 spectra were acquired in the Orbitrap at a resolution of 50,000 with TurboTMT enabled for all TMT reagents, a normal mass range, and a fixed first mass of m/z 100. The MS2 AGC target was set to a custom normalized value of 200% (absolute 1.0e5), with a dynamic maximum injection time.

### LC MS2 Data Acquisition on the Apex MS

The pooled peptides analyzed with the Eclipse MS above were sent to Thermo Fisher Scientific, San Jose, CA to be run on an Orbitrap Tribrid Apex MultiOmics MS (Thermo Fisher). Samples were injected using a Vanquish Neo Ultra-High-Performance Liquid Chromatography (UHPLC) over a 120-minute gradient on a 25 cm Aurora IonOpticks column and analyzed using a data-dependent acquisition method. MS1 scans were acquired using FAIMS CVs of -45V and -60V, 1.5s cycle time, and an Orbitrap resolution of 120,000 over m/z 400-1600. Precursors were filtered using the same set of filters above (MIPS, charge state, dynamic exclusion, and intensity). Dynamic exclusion was set with ±10 ppm mass tolerance and dependent scans were performed only on a single charge state per precursor. Selected precursors were isolated in the quadrupole with an isolation window of 0.7 m/z and fragmented with an HCD normalized collision energy of 38%. MS2 spectra were acquired using identical settings as previously stated for the Eclipse, however, an Orbitrap resolution of 45,000 and custom maximum injection time of 200ms was used on the Orbitrap Tribrid Apex.

### RTS-SPS-MS3 Data Acquisition on the Orbitrap Tribrid Apex MS using IRMPD

The same pooled peptides analyzed in the previous methods were run on the Orbitrap Tribrid Apex MS (Thermo Fisher) using a Vanquish Neo UHPLC over a 180-minute gradient on a 25 cm Aurora IonOpticks column and analyzed using a data-dependent acquisition with synchronous precursor selection and real-time search (DDA-SPS-RTS-MS) method. MS1 scans were acquired using the same settings as MS2 acquisition but without FAIMS. FAIMS was not used in this acquisition because MS3-based isolation is an alternative method for reducing ion co-isolation for TMT quantitation. Precursors were filtered using a 0.7 m/z isolation window, 35% CID collision energy, and Turbo ion trap scan rate. Real-time search was completed using a FASTA database containing reviewed Uniprot *Homo sapiens* protein sequences (20,335). Peak selection and threshold settings included TMT SPS MS3 Mode, and isobaric tag loss exclusion properties were set for TMTpro. MS3 scans were performed using 10 SPS precursors and an isolation window of 1.2 m/z. MS3 fragmentation was performed using an Infrared Multiphoton Dissociation (IRMPD) laser, with IR-TMT enabled, and detection in the Orbitrap with a resolution of 45,000 with TurboTMT set for all TMT reagents. MS3 scan range was set to 100-500 m/z with a custom AGC target of 300% and a maximum injection time of 91ms.

### Proteomics Data Analysis

Raw files from all three experiments were processed in Proteome Discoverer 3.4 (Thermo Fisher Scientific). For the Eclipse and Apex MS2 data, the processing workflow consisted of Spectrum Files RC, Spectrum Selector, Sequest HT, Percolator, Reporter Ions Quantifier, and Reporter Ions Control Channel Normalizer nodes. Spectra were searched with a FASTA database containing reviewed Uniprot *Homo sapiens* protein sequences. Sequest HT searches used a precursor mass tolerance of 10 ppm and a fragment mass tolerance of 0.02 Da, with average precursor and fragment masses set to False. The maximum number of dynamic modifications allowed was 3, which could include acetylation, methylation loss, and methylation loss plus acetylation. Static modifications included TMTpro at the N-terminus and lysine (K) residues, and carbamidomethylation at cysteine (C) residues. Consensus workflows included MSF Files, PSM Grouper, Peptide Validator, Peptide and Protein Filter, Protein Scorer, Protein Marker, Protein Grouping, Peptide in Protein Annotation, and Protein FDR Validator nodes, together with the Reporter Ions Quantifier. Reporter ion quantification settings included the quant value corrections set as true, co-isolation threshold of 30 (DD-MS2 acquisitions) or 75 (RTS-SPS-MS3 acquisitions), an SPS mass match threshold of 50%, and minimum average reporter S/N threshold of 0-10. For the Apex MS2 and SPS-MS3 data, requirement of all control channels to have abundance values was set to False, while set as True for the Eclipse data.

Data were not scaled and all peptides were used for median normalization, protein roll-up, and pairwise ratios, with no peptide modification exclusions. Protein ratios were calculated from protein abundances with a maximum allowed fold change of 100 and no imputation, and hypothesis testing used ANOVA (individual proteins). The Apex MS3 data were processed as the MS2 data but added parallel Comet and Percolator nodes to match the RTS acquisition approach. A precursor mass tolerance of 10ppm and fragment mass tolerance of 0.6 Da was used, along with IRMPD activation type for MS3. Data were filtered for protein masters equal to master, protein and protein group FDR confidence has level high, and protein and peptides with abundances in every sample. For quantitative assessment of the average ratios in Apex DD-MS3 vs. RTS-SPS-MS3 (with IRMPD), statistics was performed with a two-sided Welch t-test with unequal variance.

## RESULTS

### Evaluation of Overall Peptide Quantitation Retention

Three replicates from two clonal populations were collected at three distinct timepoints (Day 0, Day 15, and Day 28) during human iPSC differentiation into spinal motor neurons. Key stage-specific marker proteins, including OCT4, SOX2, OLIG2, MAP2, and ISL1/2, were visualized by immunofluorescence (IF) imaging to confirm motor neuron differentiation prior to MS experiments (Figure 1A). OCT4 was examined as a marker of the undifferentiated human pluripotent state^27^. At day 15, SOX2, a neural progenitor marker, and OLIG2, a motor neuron progenitor marker, were assessed via IF staining to confirm motor neuron progenitor lineage commitment^28, 29^. Validation of spinal motor neuron differentiation at day 28 was performed by evaluating MAP2 and ISL1/2 expression. MAP2 is a pan-neuronal dendritic marker, and ISL1/2 are key transcription factors involved in spinal motor neuron specification and axonal growth ^30,31^. Our IF imaging data are consistent with progression from a pluripotent state to motor neuron progenitors and differentiation into spinal motor neurons.

**Figure 1.**
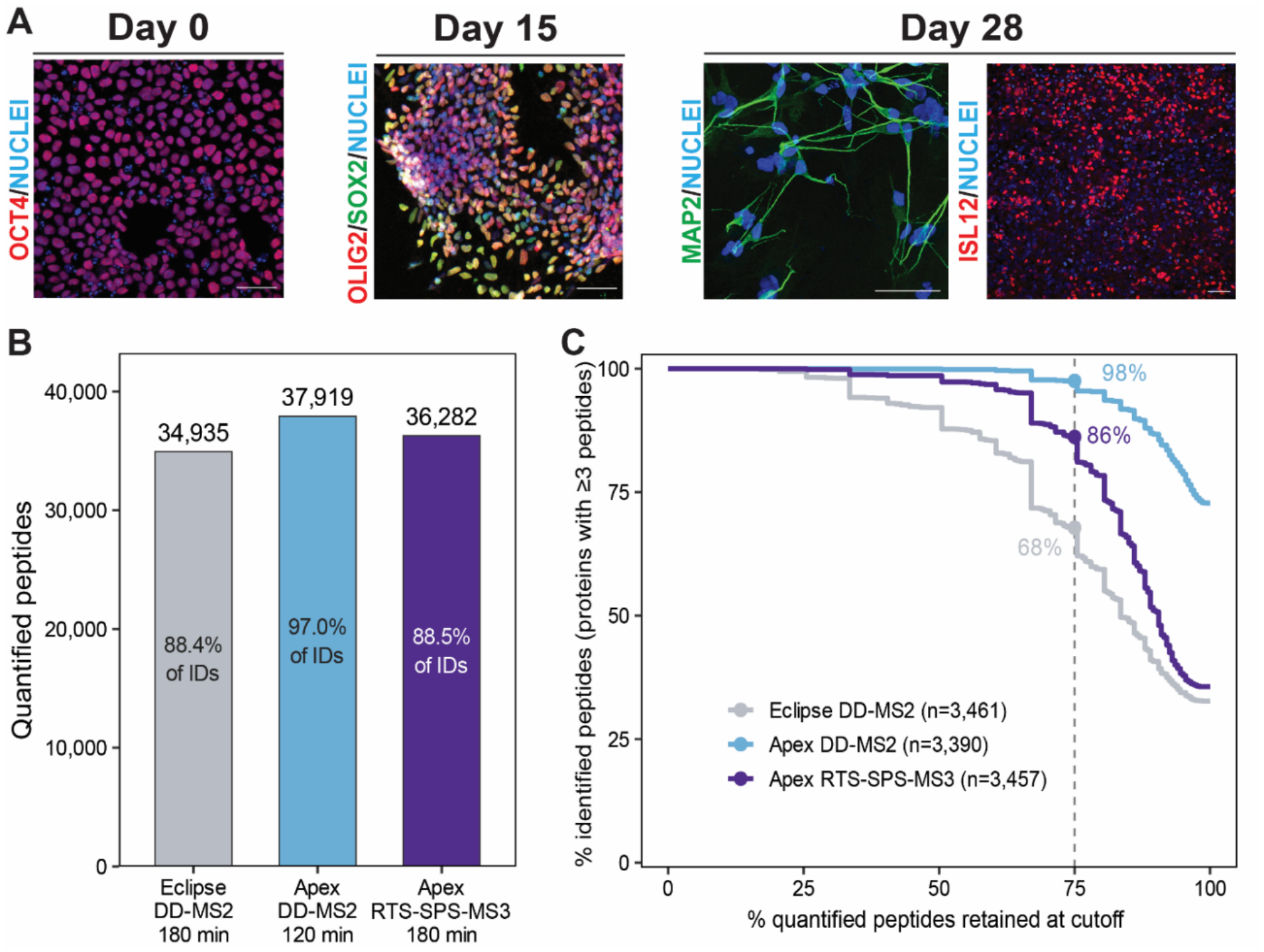
Immunofluorescence characterization and comparison of peptide-level quantitation depth and retention across acquisition strategies. (A) Representative immunofluorescence images at days 0, 15, and 28, showing OCT4, OLIG2/SOX2, and MAP2 and ISL1/2, respectively. Nuclei are stains in blue. Scale bar 50µm. (B) Number of quantified peptides for Eclipse DD-MS2 (grey), Apex DD-MS2 (blue), and Apex SPS-MS3 (purple). Labels within the bars note the percentage of identified peptides that were also quantified. (C) Retention curves showing the percentage of identified peptides from proteins with ≥3 peptides (y-axis) as a function of the percentage of quantified peptides retained at a 75% retention cutoff (x-axis). The dashed line marks 75% retention; circles and labels give the corresponding values for each method at that cutoff. The total number of proteins with at least three peptides contributing to each curve is shown in the legend.

Quantitative performance was benchmarked for the Orbitrap Tribrid Eclipse with data-dependent MS2 (DD-MS2, 180min gradient), the Orbitrap Tribrid Apex with DD-MS2 (120min gradient), and the Orbitrap Tribrid Apex with RTS-SPS-MS3 (Synchronous Precursor Selection-Real Time Search-MS3, 180min gradient) acquisition strategies (Figure S1) on 8 fractions obtained from offline high-pH reverse phase separation^10^. We compared whole proteome depth of coverage across the three acquisition strategies (Figure S2). The Apex DD-MS2 and Apex RTS-SPS-MS3 datasets contained 4,817 and 4,737 quantified proteins, respectively, compared to 4,476 for the Eclipse DD-MS2, corresponding to 7.6% and 5.8% more proteins detected on the Apex instrument. A total of 3,687 proteins were detected in common across all acquisitions, representing 82.4%, 76.5%, and 77.8% of the Eclipse DD-MS2, Apex DD-MS2, and Apex RTS-SPS-MS3 total identifications, respectively. Of the proteins outside the shared intersection, only 279 (4.9%) were unique to the Eclipse DD-MS2, whereas 417 (7.3%) and 403 (7.0%) were unique to the Apex DD-MS2 and Apex RTS-SPS-MS3, respectively. The two Apex acquisitions shared 425 proteins (7.4%) that were not quantified on the Eclipse, which is greater than the 288 (5.0%) and 222 (3.9%) proteins shared exclusively between the Eclipse and the Apex DD-MS2 or Apex RTS-SPS-MS3, respectively.

The Apex DD-MS2 yielded the highest number of quantified peptides (37,919), exceeding both the Eclipse DD-MS2 (34,935) and the Apex RTS-SPS-MS3 (36,282) even with the shorter 120-minute LC-gradient (Figure 1B). Analysis of the percentage of quantified peptides relative to the total peptide identifications further revealed a higher quantitation retention in the Apex DD-MS2 (97.0%) relative to the Eclipse DD-MS2 (88.4%) and the Apex RTS-SPS-MS3 (88.5%) methods. To assess quantitation retention at the protein level, we analyzed the percentage of identified peptides as a fraction of quantified peptides retained from a least stringent to most stringent cutoff for proteins with at least 3 unique peptides identified (Figure 1C). All three curves decrease as the quantitation retention cutoff becomes more stringent, but the steepness of the drop out differs between the three acquisition methods. At a 75% cutoff, the Apex DD-MS2 led to more retained peptide identifications (98%) compared to the Eclipse DD-MS2 (68%) and Apex RTS-SPS-MS3 (86%) acquisitions. Even at the strictest cutoff (100%), the Apex DD-MS2 retained quantitation of ∼73% of identified peptides, roughly double the ∼33% and ∼35% retained by the Eclipse DD-MS2 and the Apex RTS-SPS-MS3, respectively. Together, these results indicate that the Apex DD-MS2 acquisition provides increased peptide identification and confident quantitation retention. Of note, the Apex RTS-SPS-MS3 method also outperformed the Eclipse at the 75% cutoff using the same 180-minute LC-gradient (Figure 1C).

### Protein-Level Quantitation is Highly Reproducible Across All Acquisition Methods

Although the total number of quantified peptides was increased in the Orbitrap Apex acquisitions, we also wanted to assess the sample-level quantitative features for normalized log2 protein abundances. Within each acquisition method, the abundance distributions were highly similar across all 27 experimental samples, with comparable medians, interquartile ranges, and whisker extents, and no individual sample deviated from the multiplex distribution (Figure S2). A modest but reproducible decrease in median abundance was observed in all Day 28 samples relative to Day 0 and Day 15, regardless of genotype or acquisition method. Distributions differed in scale between acquisition methods, with the following rank order of median abundance: Apex DD-MS2 (median ∼11.2) > Eclipse DD-MS2 (∼9.7) > Apex RTS-SPS-MS3 (∼9.3). Apex DD-MS2 was shifted approximately 1.5-2 log_2_ units higher than the other two methods, with a higher interquartile range and upper whiskers than Eclipse DD-MS2 and Apex RTS-SPS-MS3. Eclipse DD-MS2 and Apex RTS-SPS-MS3 were much closer to each other, differing by only ∼0.4 log_2_ units in median, though Apex RTS-SPS-MS3 had the lowest distributions overall. This offset is consistent with the greater sensitivity of the Apex for low-abundance precursors and general acquisition differences between the MS2 and MS3 experiments.

To evaluate the agreement of protein-level quantitative measurements across the three acquisition methods, overall abundances obtained from the Eclipse DD-MS2, Apex DD-MS2, and Apex RTS-SPS-MS3 acquisitions were directly compared (Figure 2A). Mean log2 protein abundance across all 27 samples (top panel) was compared for the proteins quantified across all methods (n=3,687). Strong positive correlations were obtained for all three comparisons, with Pearson coefficients (r) of 0.870 for the Eclipse DD-MS2 versus Apex DD-MS2, 0.834 for Eclipse DD-MS2 versus Apex RTS-SPS-MS3, and 0.818 for Apex DD-MS2 versus Apex RTS-SPS-MS3. Spearman rank coefficients (ρ) were consistently higher (0.853–0.891), indicating that the relative ranking of protein abundances is more consistent across the three acquisitions than their quantitative values. The largest deviations from the y=x line occur at the lower end of the dynamic range, where the Eclipse measurements trend lower relative to the Apex DD-MS2 acquisition. Importantly, the comparison with the highest correlation (Eclipse DD-MS2 versus Apex DD-MS2) shares a similar MS2-based acquisition method, whereas comparisons including the Apex RTS-SPS-MS3 acquisition showed slightly lower agreement that could be associated with differences in ratio compression between datasets.

**Figure 2.**
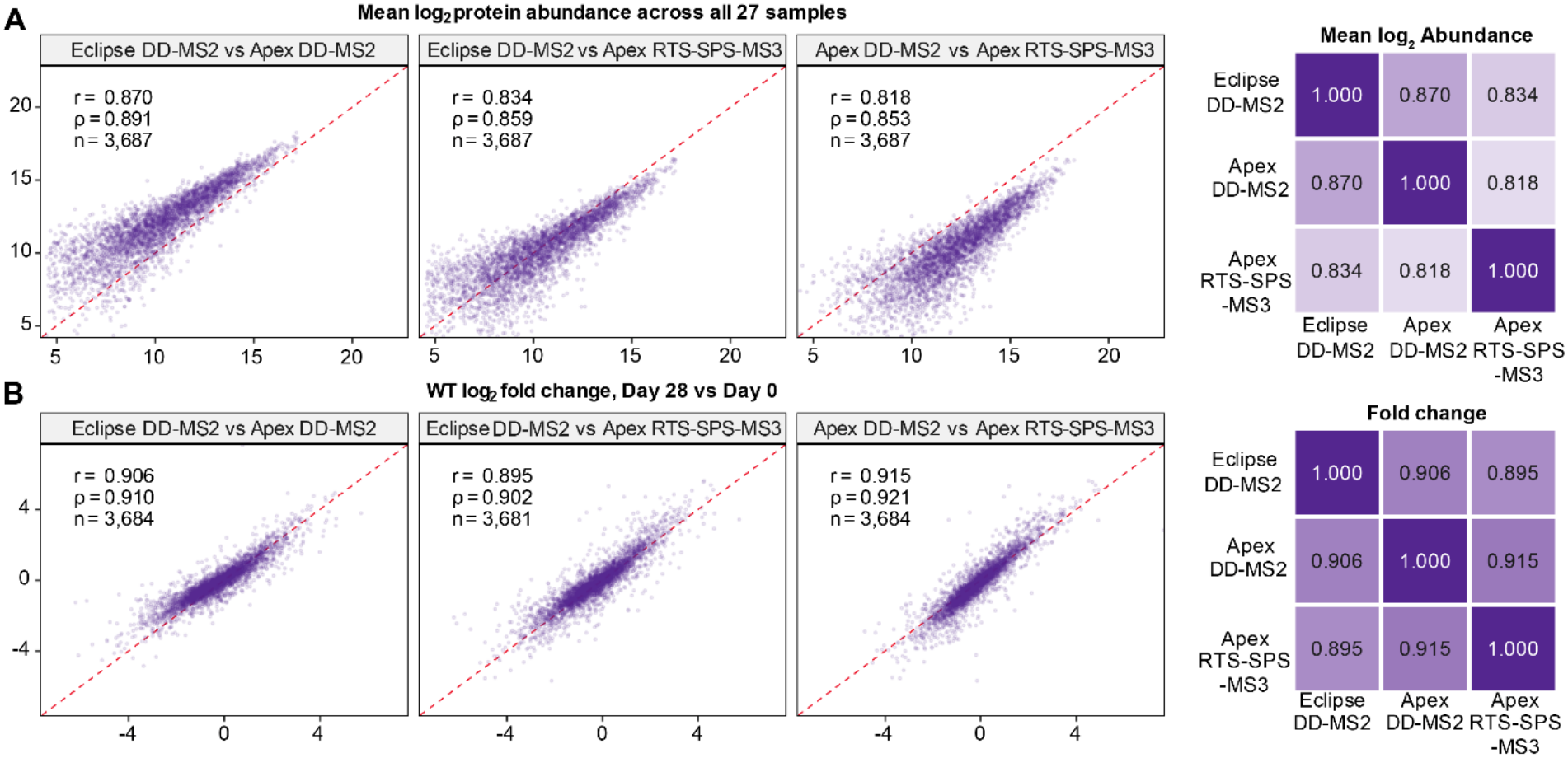
Inter-acquisition agreement of protein abundance and differentiation-associated fold changes. A) Mean log₂ protein abundance across all 27 samples (n = 3,687 proteins in each comparison) across all three acquisition strategies. B) WT log₂ fold change, Day 28 versus Day 0 (n = 3,681–3,684 proteins) across all three acquisition strategies. In each scatter plot, the red dashed line is y=x, and the Pearson (r) and Spearman (ρ) correlation coefficients are shown as an inset in each panel. The heat maps to the right summarize the Pearson correlation matrices for each comparison set.

We also compared the wild-type (WT) hiPSC log_2_ fold change between Day 28 and Day 0 (Figure 2B) to investigate the agreement across acquisitions for biologically relevant quantitative comparisons. Correlations between acquisitions were improved for the log_2_ fold-changes between WT differentiation day 28 vs. day 0 than for relative protein abundances. Interestingly, the correlation was highest in the Apex DD-MS2 versus Apex RTS-SPS-MS3 comparison, in contrast to the abundance comparison where this comparison had the lowest correlation. These data demonstrate that all three acquisition methods yield highly consistent measurements of biological change (*r* > 0.9), supporting the utility of each method for differential protein abundance analyses.

Principal component analysis (PCA) of the total quantified proteins across each dataset revealed clear separation of each dataset based on hiPSC motor neuron differentiation day (Figure S4A-C). Samples were strongly clustered by differentiation day across all three acquisitions, as indicated by color-coded groups as shown. The TMTproDeu bridge samples were localized near the center of the PCA in all three datasets, as would be expected for a pooled sample used for inter-TMTplex normalization. Although the three acquisitions had similar clustering, they differed in intra-grouping distance. The Apex RTS-SPS-MS3 yielded the tightest Day 0 and Day 15 groupings, which could reflect improved quantitative accuracy or reduced co-isolation interference from SPS-MS3 (Figure S4C).

### Protein-Level Precision Analysis of Representative Neuronal Proteins

To determine whether the improvements in quantitation retention translate to more precise measurements of neuronal markers of interest, we examined five proteins with well-established roles in neuronal differentiation -MAP2, GAP43, NCAM1, TMOD2, and CADPS^36–40^. Across all five proteins, the Apex DD-MS2 dataset included more quantified peptides than the Eclipse DD-MS2 (Figure 3A) which agrees with the peptide quantitation losses seen on the Eclipse DD-MS2 for the whole proteome (Figure 1). Notably, this impact is not limited to low-abundance proteins, as even MAP2 had 19% fewer identified peptides on the Eclipse DD-MS2 despite having over 50 peptides identified. The protein abundance coefficients of variation (CVs, measured as the standard deviation divided by the average abundance, differed substantially between the two methods. The Apex DD-MS2 yielded CVs of 7–25% across the five proteins, compared with 70– 113% for the Eclipse DD-MS2, a 3.5- to 10.7-fold decrease. The Apex CV values remained at or below 25% for these proteins of interest with relatively more (MAP2) and fewer (TMOD2 and CADPS) peptides quantified, which suggests the gain in quantitative precision is independent of the number of contributing peptides.

**Figure 3.**
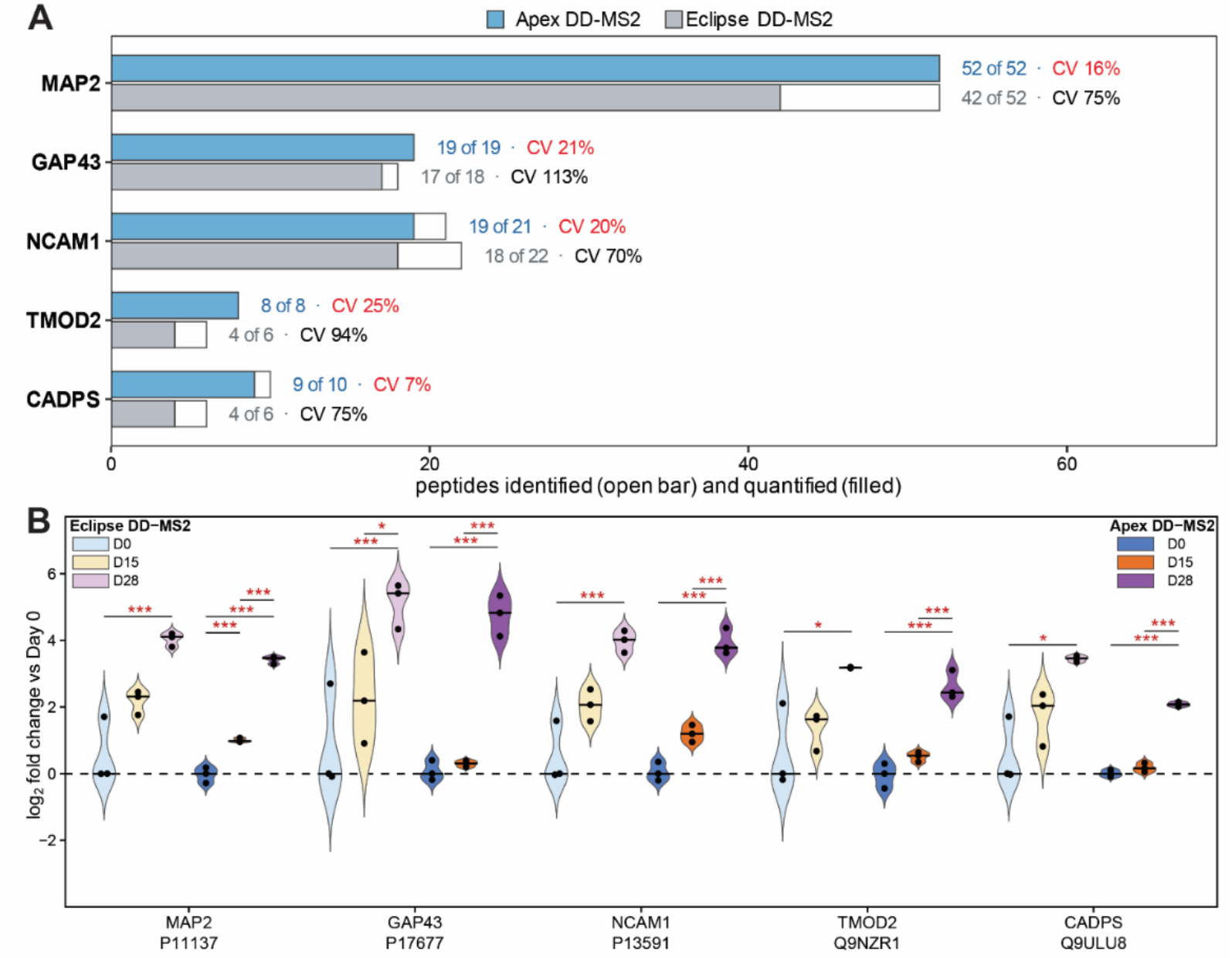
Apex DD-MS2 improves peptide quantification and measurement precision for neuronal differentiation markers. (A) Number of peptides identified (open bars) and quantified (filled bars) for five neuronal marker proteins (MAP2, GAP43, NCAM1, TMOD2, and CADPS) using Apex DD-MS2 (blue) and Eclipse DD-MS2 (grey). Blue or grey labels state the number of peptides quantified out of the total identified, followed by the coefficient of variation (CV) of the quantitation in black or red. (B) Distributions of WT log₂ fold changes relative to Day 0 for MAP2 (P11137), GAP43 (P17677), NCAM1 (P13591), TMOD2 (Q9NZR1), and CADPS (Q9ULU8) at Day 0 (D0), Day 15 (D15), and Day 28 (D28), measured on the Eclipse (light colors) and the Apex (dark colors). Violins show the density of the values, black points show individual measurements, horizontal lines mark the median, and the dashed line indicates no change relative to Day 0. Significant p values calculated in Proteome Discoverer 3.4 are represented as: *** = p ≤ 0.001, * = p ≤ 0.05.

The consequences of difference in acquisition method precision are evident at the level of differential abundance (Figure 3B). All five proteins increased from Day 0 to Day 28 during motor neuron differentiation, and the direction of change was consistent in the Eclipse DD-MS2 and Apex DD-MS2 datasets. However, the CV of the biological replicate measurements in differentiation day fold-changes differed broadly. In the Apex DD-MS2 acquisition, all proteins of interest had smaller quantitative ranges across biological replicates, except for GAP43 at Day 28, where similar CV values were observed. The decreased CV values translated into greater statistical power. Across the five proteins of interest, the Apex DD-MS2 data yielded 11 significant pairwise comparisons, compared with 6 for the Eclipse DD-MS2 data. The difference was most pronounced for MAP2, where all three pairwise comparisons (Day 0 vs. Day 15, Day 0 vs. Day 28, and Day 15 vs. Day 28) were significant in the Apex DD-MS2 dataset, whereas only one was significant in the Eclipse DD-MS2 dataset. A similar pattern was seen for NCAM1, TMOD2, and CADPS, where the Apex dataset gave two highly significant comparisons (p ≤ 0.001) per protein, whereas the Eclipse dataset gave only one. For TMOD2 and CADPS, the single Eclipse comparison reached only the least stringent significance level (p ≤ 0.05). For GAP43, which had the greatest replicate variability in the Eclipse data, both datasets had two significant comparisons, but the Day 15 vs. Day 0 comparison was highly significant (p ≤ 0.001) in the Apex dataset compared with a more relaxed significance (p ≤ 0.05) in the Eclipse dataset. Notably, the Eclipse DD-MS2 data showed wide fold-change distributions at Day 0 and Day 15, which limited the detection of significant changes even when the median fold changes were large. Together, these results indicate that the improved sensitivity and acquisition speed of the Apex translate into more complete peptide-level quantitation, substantially higher precision at the protein level, and increased detection of significant fold changes across multiple neuronal marker proteins.

### Impact of Acquisition Strategy and Differentiation Duration on Measured Fold-changes and Dynamic Range of Neuronal Markers

To illustrate how these differences manifest at the peptide level, we examined the sequence coverage of microtubule-associated protein MAP2, a canonical marker of neuronal maturation, and other neuronal markers (Figure S5)^41–43^. The Apex RTS-SPS-MS3 dataset yielded the highest sequence coverage (41%, 56 peptides) relative to the Eclipse DD-MS2 (29%, 42 peptides) and Apex DD-MS2 (38%, 52 peptides). For MAP2, the Apex RTS-SPS-MS3 method retained slightly improved peptide level coverage compared to the Apex DD-MS2 method, despite MS3-based quantitation previously being shown to result in reduced peptide identification depth^15, 16, 20^. It is important to note that the RTS-SPS-MS3 method uses CID-based fragmentation for peptide sequencing in MS2 rather than HCD fragmentation used in DD-MS2 which could also contribute to differences in sequence coverage. Taken together, these data show that the Apex RTS-SPS-MS3 workflow provides sequence coverage equal to or greater than that of the Eclipse DD-MS2 workflow for neuronal differentiation and pluripotency/proliferation markers.

To assess whether acquisition strategy affects the magnitude of protein fold-changes during neuronal differentiation from hiPSCs, we compared protein fold changes at Day 15 and Day 28 relative to Day 0 in the Apex DD-MS2 and Apex RTS-SPS-MS3 datasets (Figure 4). Earlier proteomics studies on neuronal differentiation have relied on protocols of ≤ 15 days, so our study additionally provides insights into neuronal proteome remodeling in a 28 day neuronal differentiation model^44–46^. Comparing undifferentiated hiPSCs (Day 0) to motor neuron progenitors (Day 15), our data showed significant decreases in pluripotency markers including POU5F1/OCT4, a transcription factor associated with stem cell identity (Figure 4A & B). Additional markers of pluripotency including DPPA4, KRT8, and KRT18 were also significantly decreased, consistent with an exit from the pluripotent stem cell state, in both acquisition strategies. Comparing these pluripotency markers in Day 15 vs. Day 0 across DD-MS2 and RTS-SPS-MS3, the magnitude of fold-change was consistent but often larger in the MS3 dataset with the exception of POU5F1 that ranged from a 7 (MS3) to 10-fold (MS2) decrease at Day 15 (Figure 4A & B). In the DD-MS2 data, most neuronal markers increased by 2-fold or less (INA, NEFM, NCAM, DCX, MAP2, TUBB4A, and NEFL), with MAP1B and TUBB3 reaching 5-fold increases (Figure 4A). Comparison of these same neuronal markers in RTS-SPS-MS3 revealed five of the nine markers with statistically significant increases in abundance versus three of nine in the DD-MS2 dataset (Figure 4B).

**Figure 4.**
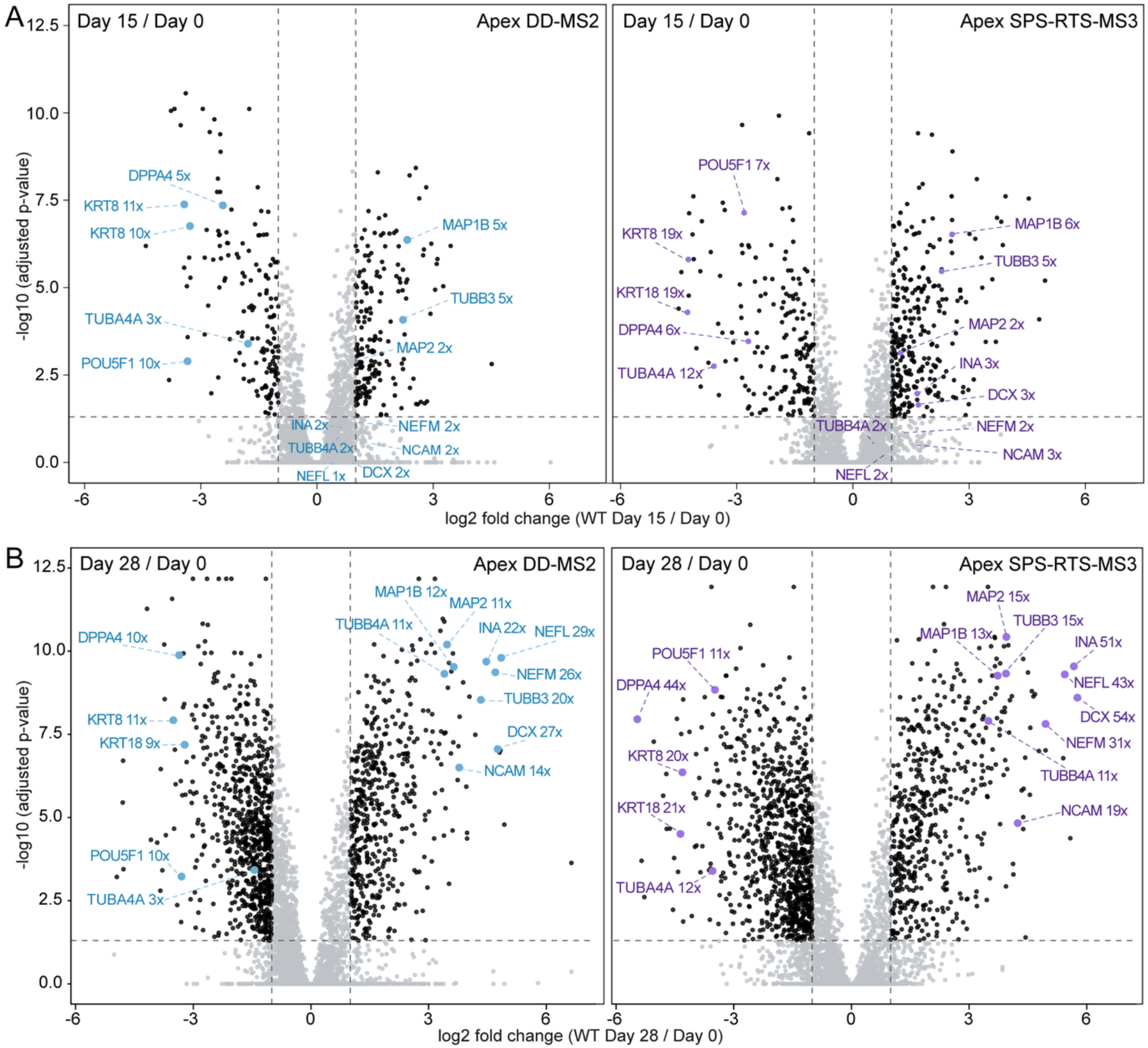
Differentiation day-dependent protein abundance changes in WT hiPSC samples for Apex DD-MS2 and Apex RTS-SPS-MS3 aquisition methods. A. Volcano plot for WT Day 15 vs/ Day 0 differentiation assessed using Apex DD-MS3 acquisition. B. Volcano plot for WT Day 15 vs/ Day 0 differentiation assessed using Apex RTS-SPS-MS3 acquisition using IRMPD. C. Volcano plot for WT Day 28 vs/ Day 0 differentiation using Apex DD-MS3 acquisition. D. Volcano plot for WT Day 28 vs/ Day 0 differentiation from Apex RTS-SPS-MS3 acquisition using IRMPD. For each volcano plots, each point represents a protein; the x-axis shows log₂ fold change and the y-axis shows −log₁₀ adjusted p-value. Dashed lines mark the fold-change (fold-change ≥ 1) and adjusted p-value cutoffs (p ≤ 0.05). Colored points and labels highlight selected proteins of interest with blue designations present in all DD-MS2 data and purple designations being present in all RTS-SPS-MS3; the absolute fold-change magnitudes are indicated beside each label.

Further differentiation to mature motor neurons at Day 28 produced a larger magnitude of abundance changes for key neuronal differentiation markers relative to both Day 0 and Day 15 datasets (Figure 4). Neuronal markers increased by roughly 11- to 29-fold in the Apex DD-MS2 data (NEFL 29x, DCX 27x, NEFM 26x, INA 22x, TUBB3 20x), and nearly all were statistically significant (Figure 4C). The Apex DD-MS2 and RTS-SPS-MS3 acquisition methods differed substantially in the magnitude of the measured changes, consistent with ratio compression with DD-MS2 even though co-isolation % allowed for MS2 based quantification was held at ≤ 30%. The Apex RTS-SPS-MS3 acquisition reported larger fold changes than the Apex DD-MS2 for INA, which increased 51-fold, NEFL 43-fold, and DCX 54-fold by RTS-SPS-MS3, compared with 22-, 29-, and 27-fold by DD-MS2 (Figure 4C & D). The pluripotency marker DPPA4 decreased 44-fold as measured by RTS-SPS-MS3 but only 10-fold by DD-MS2 at Day 28 vs. Day 0 (Figure 4D). During differentiation from hiPSCs (Day 0) to motor neuron progenitors (Day 15) to motor neurons (Day 28), TUBB3 abundance increased significantly consistent with the acquisition of a neuronal protein-expression profile (Figure 4). In contrast, TUBA4A abundance decreased, indicating that individual tubulin isotypes exhibit distinct expression patterns and functions; these opposing changes suggest remodeling of tubulin isotype composition during neuronal differentiation^47, 48^. Because TUBB3 is commonly associated with neuronal differentiation and individual tubulin isotypes can have distinct expression patterns and functions, these reciprocal changes may reflect remodeling of tubulin-isotype composition as cells differentiate. However, our data do not establish a direct compensatory relationship between TUBA4A and TUBB3. Together, these data show that both the duration of differentiation and the choice of acquisition strategy strongly influence the apparent magnitude of neuronal proteome remodeling during hiPSC differentiation. Remarkably, the hiPSC proteome displayed a range of magnitude changes spanning a nearly 100-fold abundance range (from a 44-fold decrease to a 54-fold increase) that was readily quantifiable using the Apex RTS-SPS-MS3 acquisition method with IRMPD fragmentation and a 28-day motor neuron differentiation protocol (Figure 4D).

In addition to cell differentiation marker assessment, we wanted to perform a global analysis of the differences between DD-MS2 and RTS-SPS-MS3 quantitation in our Day 28 vs. Day 0 comparison data. We compared the log_2_ protein fold changes between day 0 and day 28 of WT differentiation of a common set of 4,143 proteins quantified in all three acquisition workflows (Figure 5). We hypothesized that if ion co-isolation interference associated ratio compression limits DD-MS2 fold-change magnitude, then RTS-SPS-MS3 should report an overall larger range of fold-change values. For the 4,143 proteins quantified by all three methods, the middle 50% of log_2_ fold-change values was centered near no change at Day 28 vs. Day 0 and was similar across all methods as would be expected (Figure 5A). The middle 95% of log_2_ fold-change values spanned a range of -5.5 to 6.6 for Eclipse DD-MS2 and a range of -4.5 to 6.0 log_2_ fold-change for Apex DD-MS2. Notably, the Apex RTS-SPS-MS3 produced the largest absolute magnitude changes, with a range of log_2_ fold-change values range of -6.2 to 9.5. These results are consistent with previously reported ratio compression of reporter ion ratios in MS2-based isobaric tagging experiments, which arises from co-isolation and co-fragmentation of ion precursors. Furthermore, our findings clearly show that RTS-SPS-MS3 acquisition using IRMPD as the MS3 fragmentation method extends the dynamic range of the fold-change values as has been reported for HCD-based MS3 quantitative methods^12, 13, 15–18, 20^.

**Figure 5.**
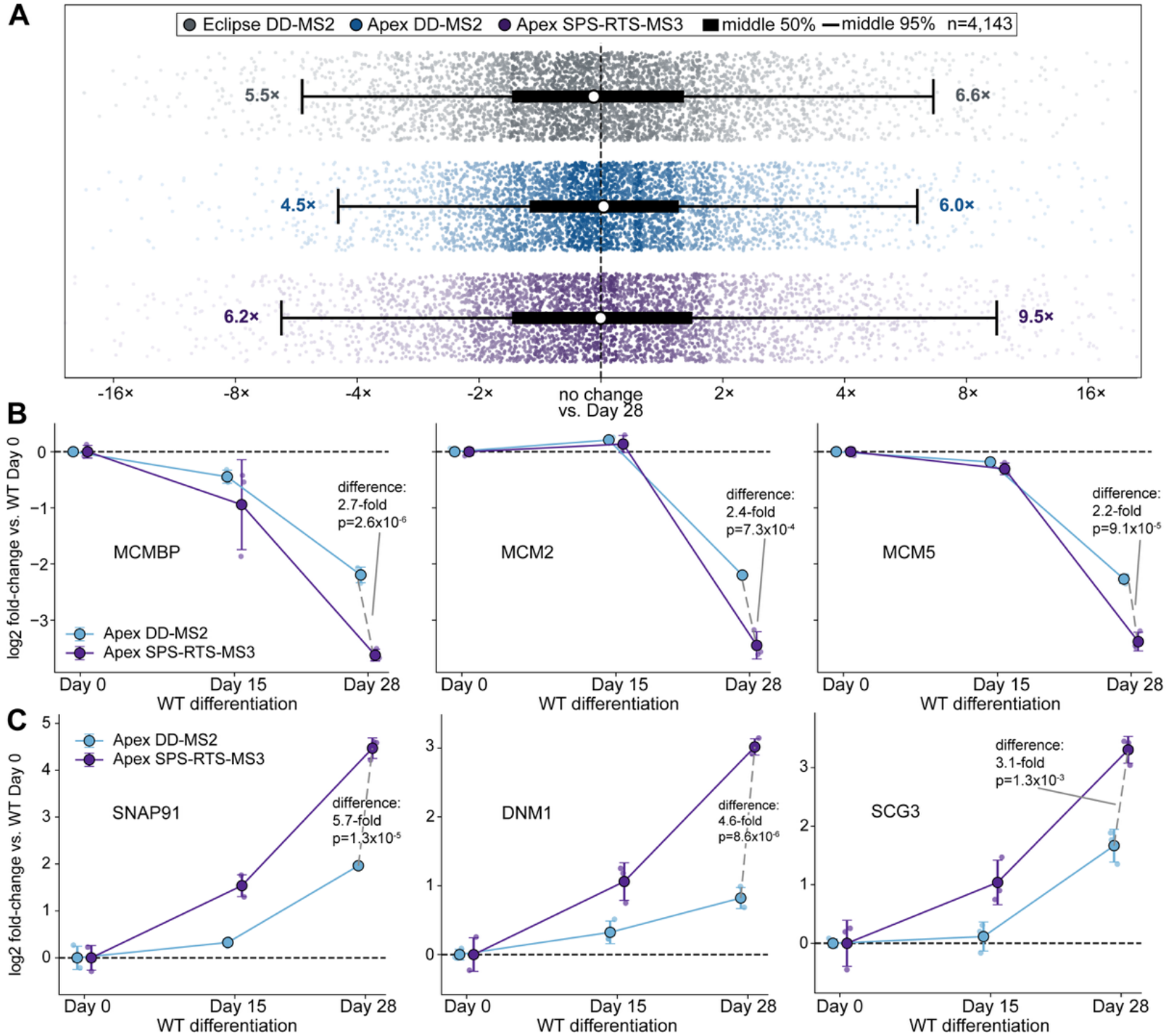
TMT ratio compression and its impact on measured log_2_ fold changes in DD-MS2 versus SPS-MS3 acquisition in the Apex instrument. (A) Distribution of protein fold changes (WT Day 28 vs. Day 0) for Eclipse DD-MS2 (grey), Apex DD-MS2 (blue), and Apex RTS-SPS-MS3 (purple) (n = 4,143 proteins). Each point is one protein; white circles represent the mean, thick bars span the middle 50% of values, and thin bars span the middle 95%. The labeled values at the ends of each bar are the fold changes at the 2.5% and 97.5% percentile points. SPS-MS3 showed the widest fold-change range (6.2× to 9.5×), compared with 4.5× to 6.0× for Apex DD-MS2 and 5.5× to 6.6× for Eclipse DD-MS2, consistent with reduced ratio compression from co-isolation interference. (B–C) Log₂ fold changes versus WT Day 0 across differentiation (Day 0, Day 15, Day 28) for Apex DD-MS2 (blue) and Apex RTS-SPS-MS3 (purple) for neuronal proteins that have (B) decreased (MCMBP, MCM2, MCM5) or (C) increased (SNAP91, DNM1, SCG3) fold changes in the RTS-SPS-MS3 acquisition (purple) compared to the DD-MS2 (blue) on the Apex instrument. Large circles are the mean, small points are individual replicates, and error bars show standard deviation. Labels give the fold-change difference between methods at Day 28 and the associated p-value by t-test.

To directly compare the consequences of the likely TMT ratio compression, we have plotted the log_2_ fold-changes relative to WT Day 0 across the differentiation time course (day 0, day 15, and day 28) for representative proteins from three response groups. Our findings are illustrated as Figure 5B&C and Figure S6. We focused our analysis on proteins involved in cell cycle and neurogenesis (MCMBP, MCM2, MCM5, TUBB3, MAP1B, and TUBB4A), synapse development (SNAP91 and DNM1), and neuronal secretory pathways (SCG3)^49–57^. For proteins decreasing in abundance across differentiation due to a reduction in cell cycle progression, there was a significant difference in the magnitude of change by day 28 in the Apex RTS-SPS-MS3 acquisition compared to the Apex DD-MS2 (t-test p ≤ 0.05, Figure 5B). A similar trend was seen for proteins increasing across differentiation (SNAP91, DNM1, and SCG3), where there was a range of 3- to 6-fold log_2_ fold-change increases in abundance in the Apex RTS-SPS-MS3 dataset (p ≤ 0.05, Figure 5C). Notably, the highly abundant proteins TUBB3, MAP1B, and TUBB4A increased between 11- to 17-fold across differentiation and were similarly quantified by both methods (Figure S6). This is most likely because higher-abundant targets have lower overall levels of co-isolation interference relative to moderate to lower-abundant targets. Collectively, these results demonstrate that the choice of acquisition method has a meaningful protein-dependent impact on the range of measured abundance changes in TMT-based proteomics on the Orbitrap Tribrid Apex. Our findings also clearly demonstrate that IRMPD-based MS3 fragmentation in an RTS-SPS-MS3 acquisition strategy has improved performance in the overall magnitude of fold-change levels relative to DD-MS2 based methods.

## DISCUSSION

This study benchmarks three TMTproDeu acquisition methods on two Tribrid mass spectrometers in a complex hiPSC-derived motor neuron differentiation model and shows that the workflows provide complementary quantitative strengths for global proteomics. Across the 27 experimental samples, the methods showed strong agreement in protein abundance and differentiation-associated fold-change patterns, indicating that they captured similar broad proteomic trends. At the same time, Apex DD-MS2 quantified the largest number of peptides and retained a greater fraction of peptide identifications for quantitation than the other workflows. For five neuronal proteins selected for closer analysis, Apex DD-MS2 also produced substantially lower abundance CVs than Eclipse DD-MS2 and detected more significant pairwise changes. These results support Apex DD-MS2 as a strong option when peptide-level quantitative retention and reproducibility are priorities under the conditions tested.

Apex RTS-SPS-MS3 acquisition revealed a distinct quantitative advantage producing a broader distribution of fold changes than either DD-MS2 workflow and reporting larger changes for several proteins across the 28 Day differentiation process. For example, the MS3 workflow measured greater increases in selected neuronal proteins and a greater decrease in DPPA4 than observed by Apex DD-MS2. The larger magnitude of abundance changes with RTS-SPS-MS3 is consistent with reduced ratio compression in MS3-based reporter-ion quantitation, a known advantage for MS3 acquisition methods. The response was protein-dependent, however; some highly abundant neuronal proteins showed similar changes across workflows. Thus, these findings confirm that acquisition strategy can affect the magnitude of individual protein abundance changes even when the methods agree on the overall direction of proteome remodeling. Both the Eclipse DD-MS2 and the RTS-SPS-MS3 acquisition were performed with an 180-minute LC-gradient for each of the 8 fractions analyzed. The Apex RTS-SPS-MS3 acquisition resulted in quantitation of 5.8% more proteins and ∼5% more peptides than the Eclipse DD-MS2 dataset. These findings suggest that the increased acquisition speed and ion parallelization of the Apex Tribrid Orbitrap allows for improved proteome quantitative depth in addition to measured fold-change magnitude relative to the DD-MS2 method on the Eclipse Tribrid Orbitrap.

Prior work provides independent support for the potential of IRMPD reporter-ion generation in multiplexed MS3^23, 24^. In an 18-plex TMTpro single-cell workflow, IR-TMT increased reporter-ion signal and the number of quantified precursors relative to HCD SPS-MS3, while maintaining comparable quantitative accuracy in direct comparisons^23^. Although that approach combined infrared photoactivation with reporter-ion parking and differs from the Apex RTS-SPS-MS3 workflow used here, our results extend the evidence for the utility of IRMPD fragmentation in SPS-MS3 for reporter ion release by demonstrating strong proteome coverage and a broad distribution of measured fold changes in a 31-plex TMTproDeu differentiation experiment. Because IRMPD was not directly compared with HCD under matched conditions in our study, the observed performance should be attributed to the configured workflow as a whole. Together, these studies could motivate additional direct benchmarking of IRMPD and HCD reporter ion experiments across matched acquisition settings, multiplex sizes, and known-ratio standards.

The hiPSC differentiation model makes the distinctions between acquisition method biologically relevant as multiple coordinated transitions occur across each differentiation state rather than single abundance shifts. MAP2 IHC staining revealed the success of the differentiation protocol, but it did not capture the depth of quantitative differences revealed through each proteomics acquisition strategy. NCAM1 abundance increased during the 28-day motor neuron differentiation, and the Apex DD-MS2 workflow detected more significant pairwise changes than Eclipse DD-MS2. For NCAM1, Apex DD-MS2 showed two highly significant comparisons (p ≤ 0.001), whereas Eclipse DD-MS2 showed one significant comparison. This difference is consistent with the lower variability observed for the neuronal proteins measured on the Apex and illustrates how acquisition-dependent precision can affect the statistical detection of protein-abundance changes. More broadly, the comparison shows that methods may capture the same direction of biological change while differing in their ability to resolve that change across differentiation stages.

Study limitations: The three acquisitions compared here differed in several variables beyond instrument and scan type, including LC system and gradient length (120 versus 180 min), FAIMS use and compensation voltages, injection volume, MS1 and MS2 resolution, collision energy, in addition to fragmentation mode (HCD versus IRMPD). As a result, differences in quantitative performance cannot soley be attributed to any single factor, and the comparisons should be read as a benchmark of each method as configured rather than a controlled comparison of instruments or acquisition modes. Systematic studies that vary one parameter at a time, ideally with technical replicate injections, would be needed to separate the contributions of instrument hardware, software, LC gradient, and MS3 acquisition strategy. Collectively, the Orbitrap Tribrid Apex extends the analytical performance of isobaric TMT-labeled proteomics by pairing more complete and reproducible DD-MS2 quantitation with RTS-SPS-MS3 measurements that reveal a broader range of protein fold changes.

## FUNDING

This work was supported by the National Institute of Neurological Disorders and Stroke (NINDS) grant numbers R01NS121550 (A.L.M.) and R01NS131620 (D.J.M). The Center for Proteome Analysis receives support from 3UL1TR002529 and P30CA082709.

## AUTHOR CONTRIBUTIONS

K.M.C. – experimental design, data acquisition, data analysis, writing and revision of manuscript

E.M.A. -experimental design, data acquisition, writing and revision of manuscript

J.M.D. – data acquisition, data analysis, writing and revision of manuscript

W.R.S. – data acquisition, writing and revision of manuscript

E.H.D. – experimental design, data acquisition, writing and revision of manuscript

A.L.M. – funding acquisition, experimental design, data analysis, writing and revision of manuscript

D.J.M. – funding acquisition, experimental design, revision of manuscript

## Conflict of Interest

J.M.D is an employee of Thermo Fisher Scientific. The remaining authors declare no competing financial interest.

## Acknowledgements

The authors gratefully acknowledge the National Institutes of Health for support of this work, through the funding mechanism reported above. We would also like to thank all members of the Center for Proteome Analysis and the Mosley lab for discussions and input on this work. A special thanks also to Patrick Bohman for study coordination with the Thermo Scientific Demo Lab. Acquisition of the Eclipse Tribrid Orbitrap mass spectrometry data in this work was performed by the Indiana University School of Medicine Center for Proteome Analysis. Acquisition of the IUSM Center for Proteome Analysis’ instrumentation used for this project was provided by the Indiana University Precision Health Initiative. The authors also acknowledge the Indiana University Pervasive Technology Institute for providing storage resources that have contributed to the research results reported within this paper. The Apex mass spectrometer datasets were acquired at the Thermo Scientific Demo laboratory and we would like to thank them for their infrastructure support for these studies.

## Supporting Information

### Supplemental Figures

**Figure S1.**
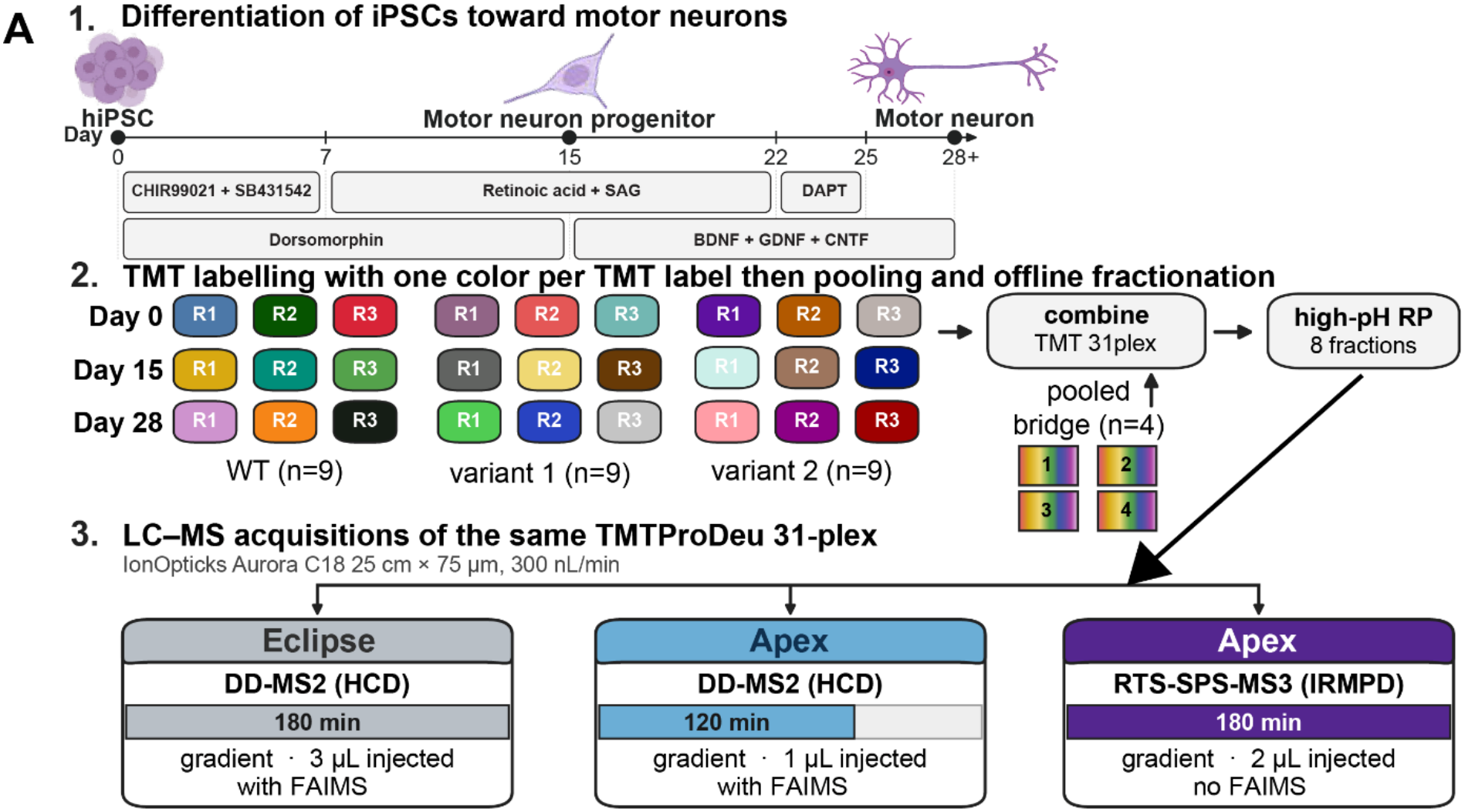
Experimental design for comparing three TMT acquisition strategies on the same TMT-multiplexed sample. (A) (1) Human iPSCs were differentiated into motor neurons and sampled at Day 0 (iPSC colony), Day 15 (neural progenitor), and Day 28 (motor neuron) as described in the methods. (2) Samples from wild-type (WT) cells and two variant lines (variant 1 and variant 2) were collected at each time point in biological triplicate (R1-R3; n = 9 per genotype; 27 samples in total). Each sample was labeled with a unique TMTProDeu (represented as one color per label), and the samples were combined with four pooled bridge channels (n = 4) into a single 31-plex. The combined sample was fractionated offline into eight fractions by high-pH reversed-phase (RP) chromatography. (3) The same fractions were analyzed on an Orbitrap Tribrid Eclipse or an Orbitrap Tribrid Apex mass spectrometer using three acquisition strategies, each with an IonOpticks Aurora C18 column (25 cm × 75 µm) at 300 nL/min: DD-MS2 (HCD) on the Eclipse; DD-MS2 (HCD) on the Apex; and RTS-SPS-MS3 (CID, IRMPD) on the Apex.

**Figure S2.**
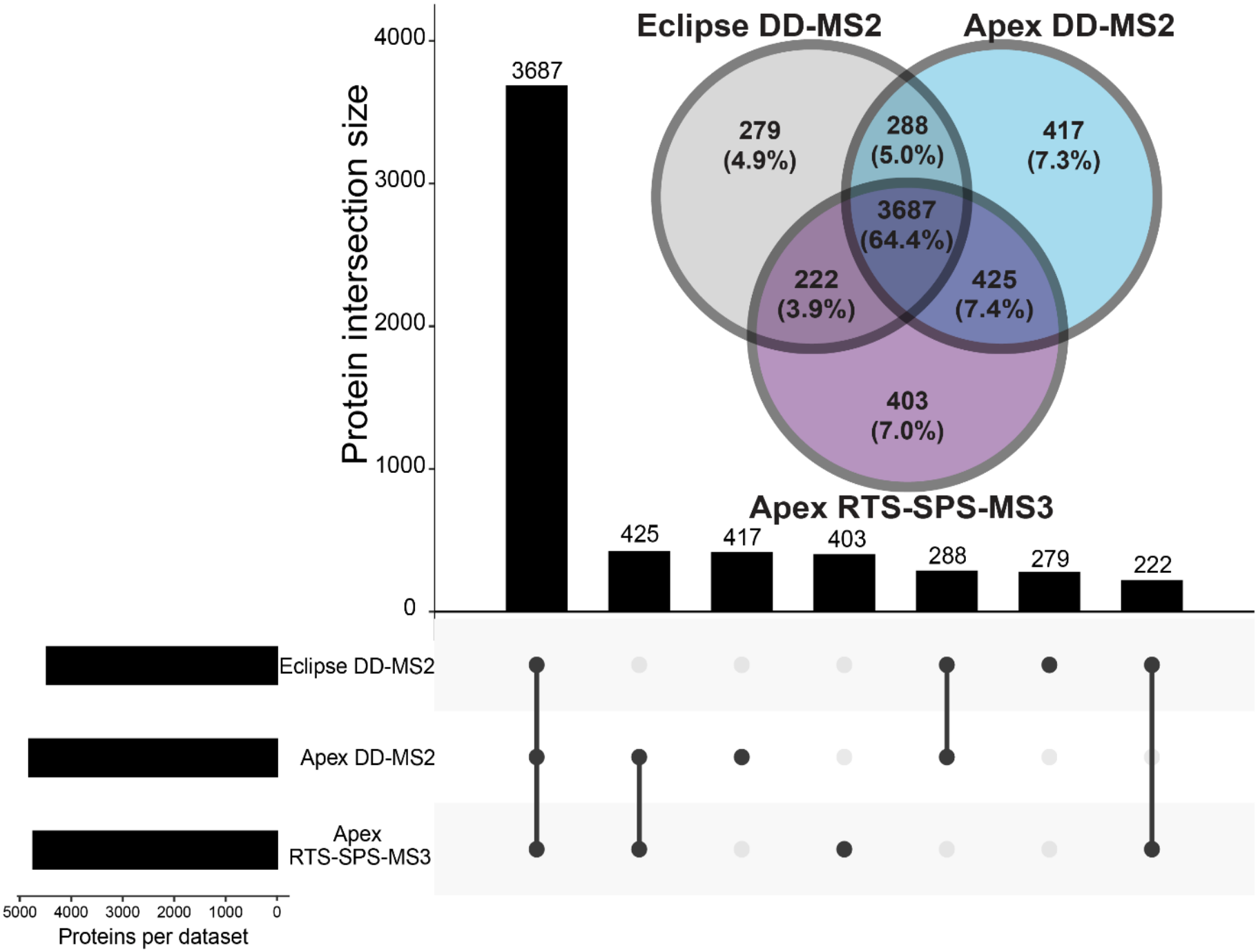
Global comparison of proteome profiles across acquisition methods. UpSet plot and Venn diagram showing the overlap of quantified proteins among the three datasets. Horizontal bars show the number of proteins per dataset, and vertical bars show the size of each intersection.

**Figure S3.**
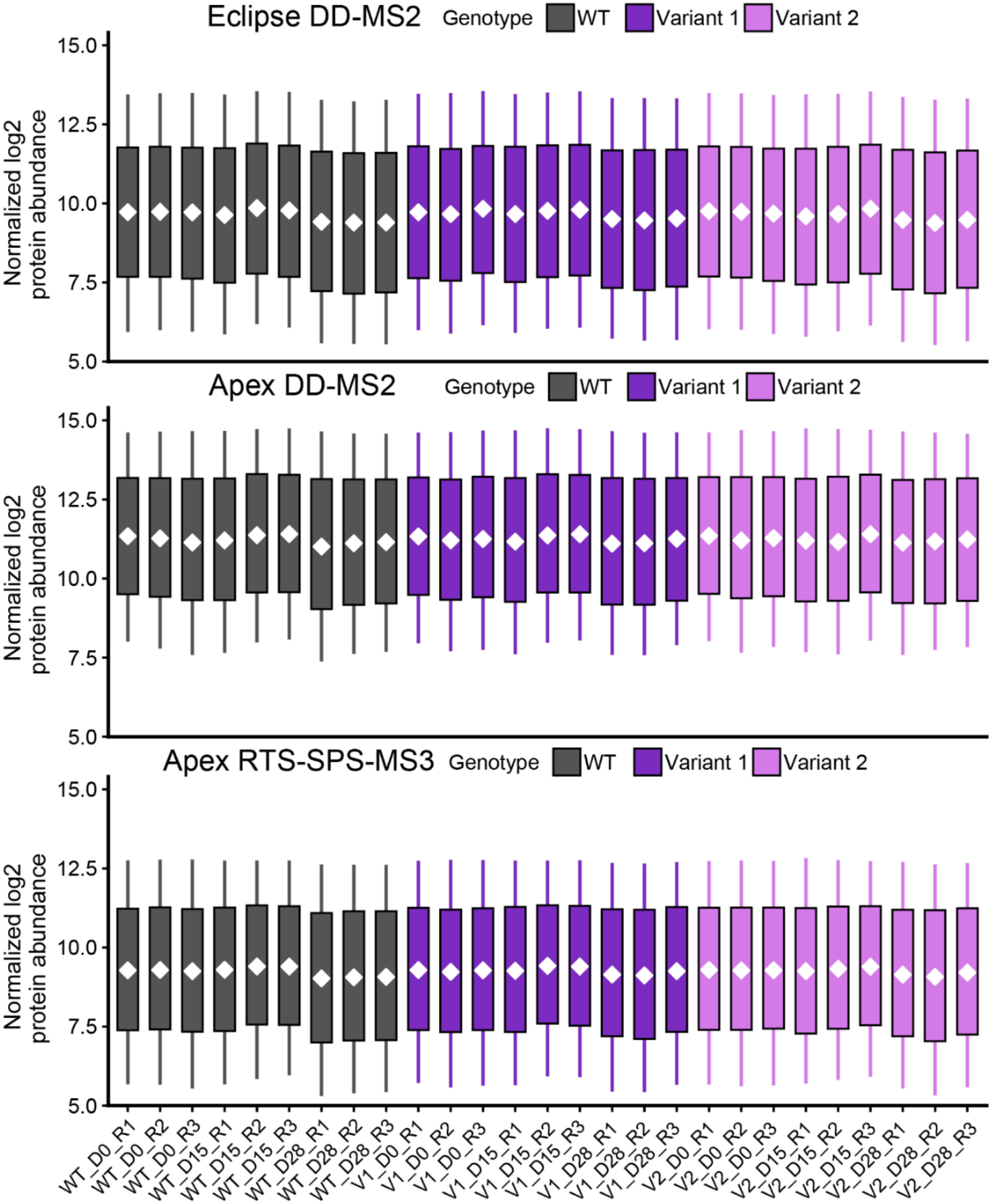
Distribution of normalized log_2_ protein abundances across samples and acquisition methods. Box plots of the normalized log_2_ protein abundance for each of the 27 TMT-labeled samples (three genotypes × three differentiation time points × three replicates) acquired with (top) Eclipse DDMS2, (middle) Apex DDMS2, and (bottom) Apex RTS-SPS-MS3. Samples are colored by genotype: WT (grey), variant 1 (purple), and variant 2 (pink). Sample labels indicate genotype, differentiation day (D0, D15, D28), and replicate (R1–R3). Boxes span the interquartile range, whiskers extend to 1.5 × IQR, and white diamonds denote the mean.

**Figure S4.**
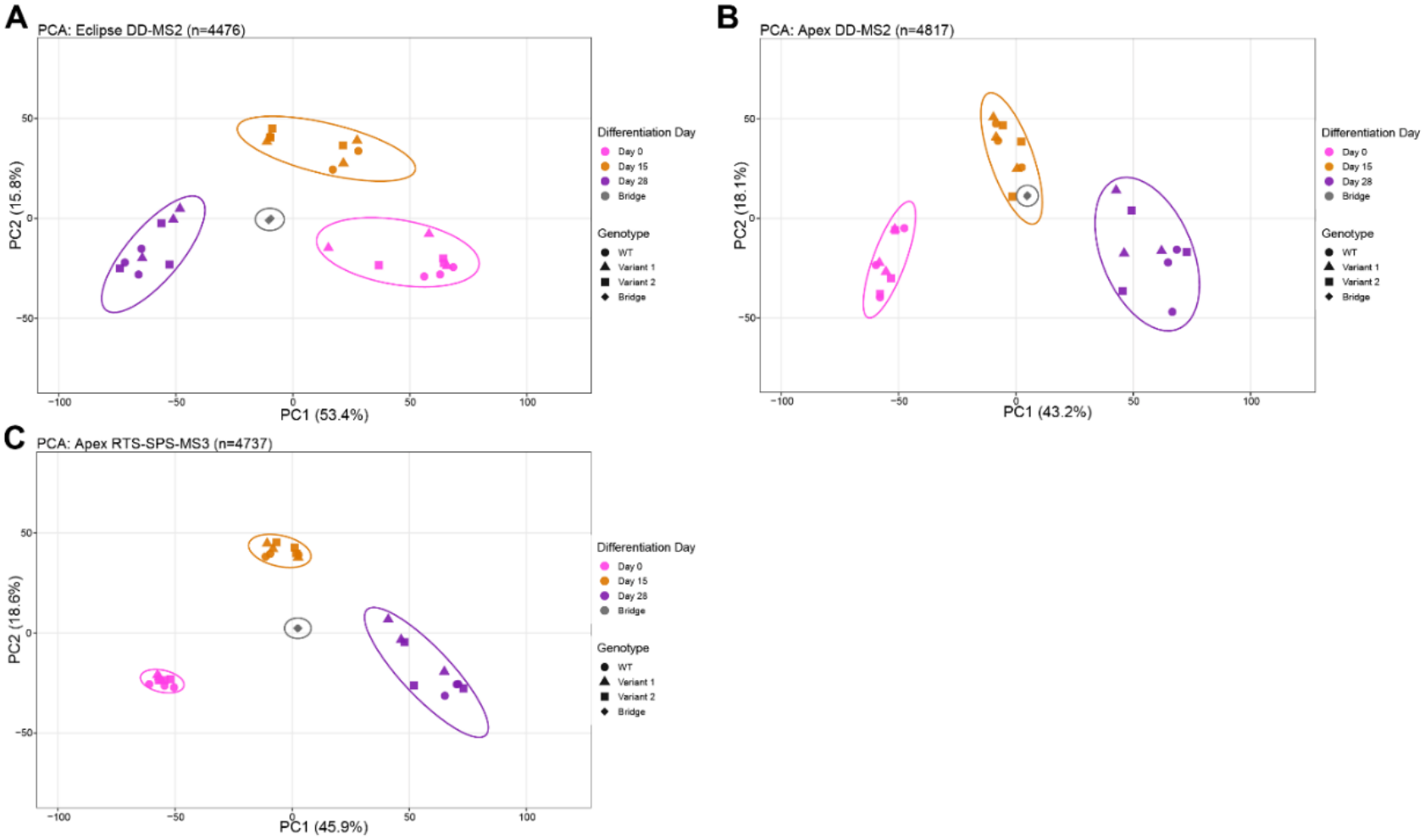
Global comparison of proteome profiles across acquisition methods. (A–C) Principal component analysis (PCA) of normalized protein abundances quantified by (A) Eclipse DD-MS2 (n = 4476 proteins), (B) Apex DD-MS2 (n = 4817), and (C) Apex RTS-SPS-MS3 (n = *4737). Percentages in parentheses are the variance explained by PC1 and PC2. Point color indicates differentiation day (Day 0, pink; Day 15, orange; Day 28, purple) and point shape indicates genotype (WT, circle; Variant 1, triangle; Variant 2, square). The pooled bridge samples are shown as grey diamonds. Ellipses enclose samples from each differentiation day*.

**Figure S5.**
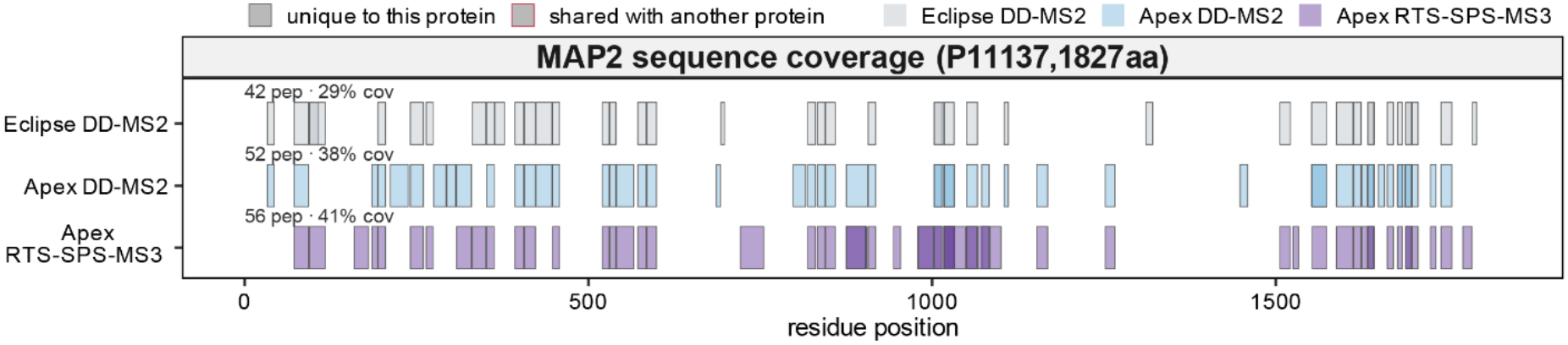
Protein sequence coverage across acquisition strategies for neuronal differentiation and pluripotency/proliferation markers. (B) Sequence coverage of MAP2 (P11137) for Eclipse DD-MS2 (grey), Apex DD-MS2 (blue), and Apex RTS-SPS-MS3 (purple). Each box is one quantified peptide positioned along the protein sequence. Darker shading indicates overlapping peptides. The number of peptides and percent coverage are labeled above each track.

**Figure S6.**
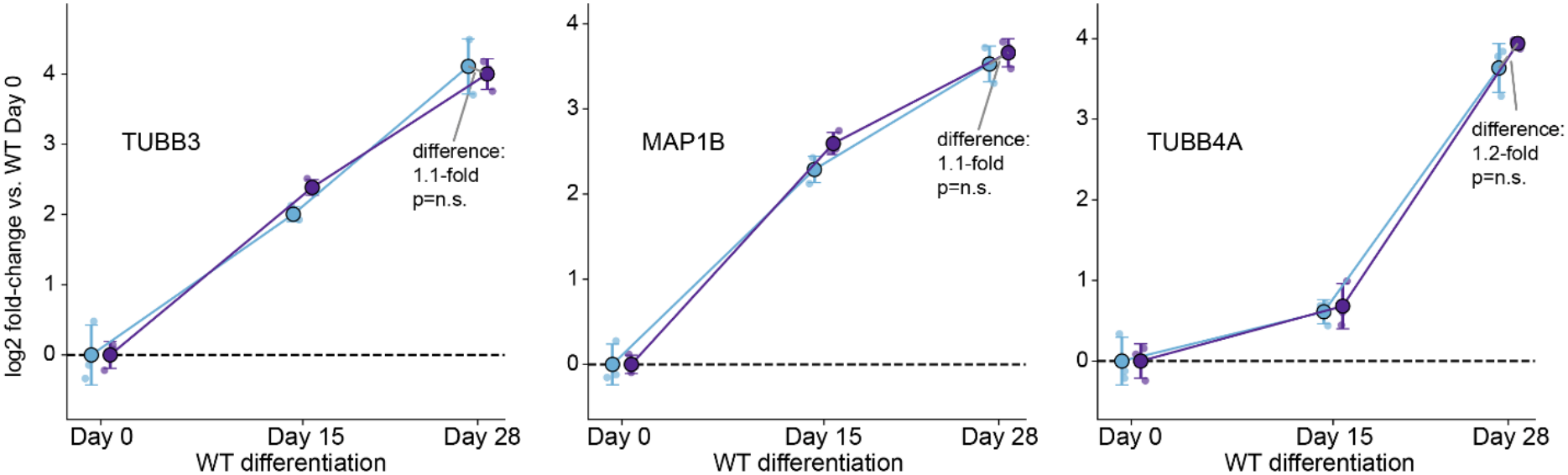
Minimal impact of TMT ratio compression in measured log_2_ fold changes in DD-MS2 versus RTS-SPS-MS3 acquisition in the Apex instrument. Log_2_ fold-change relative to WT Day 0 for TUBB3, MAP1B, and TUBB4A across differentiation (Day 0, 15, and 28) measured by Apex DD-MS2 (blue) and Apex RTS-SPS-MS3 (purple). Small points show individual replicates, large circles show the mean, and error bars represent SD (n = 3). The dashed line marks no change relative to WT Day 0. Annotations give the fold difference between methods at Day 28 (1.1-, 1.1-, and 1.2-fold for TUBB3, MAP1B, and TUBB4A, respectively), none of which was statistically significant (n.s.; t test).

